# Proteomics identifies plasma FAM177A1 and immune mediators as potential disease biomarkers for patients diagnosed with FAM177A1-Related Disorder

**DOI:** 10.64898/2026.12.09.772594

**Authors:** Anna C. Pfalzer, Helen Hernandez, Ricardo N. Ramirez, Jill Hawkins

## Abstract

**Background:** FAM177A1-related disorder is a rare genetic condition caused by biallelic loss-of-function variants in FAM177A1. Accessible biomarkers that reflect the underlying molecular defect could support disease characterization and future therapeutic development. However, circulating protein biomarkers for this disorder have not been established.

**Methods:** We performed plasma proteomic profiling using the SomaScan v4.1 platform in six affected individuals from three unrelated families, three unaffected siblings, and six unaffected carrier parents. Data from 18 age- and sex-matched pediatric controls, profiled on SomaScan v5.0, were integrated with the family cohort, yielding 33 samples. To prioritize robust candidates in the setting of small sample size and cross-cohort analytical batch confounding, we applied a combined-evidence framework incorporating patient–control differences, within-family comparisons, and protein abundance patterns consistent with autosomal recessive inheritance. Candidate robustness was further assessed through sensitivity analyses and comparison with an additional collection-site-matched control panel.

**Results:** Plasma FAM177A1 was markedly depleted in affected individuals, with approximately 35-fold lower abundance than in controls. Unaffected carrier parents exhibited intermediate protein levels, consistent with a gene-dosage pattern, and the reduction was observed across all three unrelated families. FAM177A1 was the strongest candidate across patient–control and within-family analyses and remained robust in sensitivity analyses and comparison with an additional panel of seven collection-site-matched controls. The combined-evidence framework identified 42 candidate proteins, comprising 11 higher-confidence and 31 lower-confidence candidates. Several higher-confidence candidates, including TNFRSF1B, BTK, GRB2, and CSK, were associated with immune-related signaling. However, these secondary candidates require independent confirmation.

**Conclusions:** This study identifies marked depletion of plasma FAM177A1 as a compelling candidate blood-based biomarker of FAM177A1-related disorder. The observed pattern across affected individuals, carrier parents, and controls supports further investigation of its relationship to FAM177A1 genotype. Independent assay validation and replication in larger cohorts are needed to establish analytical performance, diagnostic utility, and potential applications in longitudinal monitoring or therapeutic studies. The findings also provide a prioritized set of additional protein candidates for future investigation.

## Introduction

FAM177A1 Disorder is an ultra-rare autosomal recessive neurodevelopmental disorder that presents with global developmental delay, dysmorphic facial features, musculoskeletal abnormalities, susceptibility to infections, fine and gross motor impairment, mild to severe autistic features, and intractable epilepsy^1,2^. The Family with Sequence Similarity 177 Member 1A (FAM177A1) gene is relatively small (3 kB) and is nearly ubiquitously expressed throughout the human body^1,3^. All known pathogenic variants in FAM177A1 are frameshift, nonsense variants, or deletions that span the entire FAM177A1 gene^1^. These variants all result in premature protein truncation or lack of expression entirely, yielding a clear loss of function (LoF) phenotype. Functional studies using cell lines and zebrafish models have localized FAM177A1 to the Golgi complex and begun to clarify its role in Golgi biology^1,4^ and inflammatory response^5^, adding to the earlier understanding of its involvement in neurogenesis^6^. Treatment strategies which can rescue these molecular phenotypes caused by the lack of FAM177A1 expression could have clinical benefit. The leading treatment options for FAM177A1-related disorder are gene therapies to re-introduce a functional copy of FAM177A1 or small molecules capable of rescuing molecular and behavioral phenotypes.

Regardless of the therapeutic approach pursued, clinical trials for candidate therapeutics will require objective, quantifiable outcomes and biomarkers capable of detecting treatment effect in a small and phenotypically heterogeneous population^7,8^. Clinical and behavioral endpoints, while essential, are often subject to high inter-rater variability, floor and ceiling effects, and slow rates of change relative to typical trial durations — limitations that are especially pronounced in pediatric neurodevelopmental and neurodegenerative disease, where subtle shifts in motor function or seizure burden may take months to manifest reliably^7,9,10^. A molecular biomarker that tracks disease activity or treatment response would substantially de-risk trial design by enabling earlier and more sensitive detection of pharmacodynamic effect, supporting patient stratification, and providing a bridge between preclinical efficacy signals and clinically meaningful outcomes.

Blood is a particularly attractive matrix for this purpose. Unlike cerebrospinal fluid or tissue biopsy, peripheral blood sampling is minimally invasive, feasible to collect longitudinally in young children, and compatible with the multi-site, geographically distributed recruitment strategies often necessary for ultra-rare disease trials. Given that FAM177A1 is expressed nearly ubiquitously across human tissues^1,3^, it is plausible that its loss produces detectable downstream molecular consequences not only in the central nervous system but also in circulating blood cells or plasma — whether through altered Golgi trafficking of secreted or surface proteins, transcriptional changes in peripheral immune cells, or shifts in circulating metabolites. This raises the possibility that a peripheral biomarker could serve as an accessible proxy for disease processes occurring primarily in neural tissue, an approach with precedent in biomarker strategies developed for other rare neurological disorders.

To date, no such biomarker has been identified or validated for FAM177A1 Disorder. Here, we report a preliminary screen of peripheral blood samples from genetically confirmed FAM177A1 patients, carrier parents and siblings and unrelated age-matched controls. Our findings provide strong evidence that expression of FAM177A1 protein, in addition to select inflammatory and mitochondrial proteins, could be potential biomarkers for patients diagnosed with FAM177A1-related disorder.

## Methods

### 1. Cohort and sample collection

#### 1.1 FAM177A1 cohort

Fifteen plasma samples were collected from three unrelated families (pedigrees) harboring biallelic FAM177A1 loss-of-function variants (Family A, Family B, Family C). Each family contributed two affected patients, one or more unaffected siblings, and both obligate-carrier parents, yielding six affected patients, three unaffected siblings, and six unaffected parents in total. Patient ages at draw ranged from 6 to 18 years; parent ages ranged from 31 to 57 years; sibling ages ranged from 10 to 19 years. Whole blood was drawn into EDTA tubes and processed to plasma by standard centrifugation at 5000 rpm for 10 minutes at room temperature; aliquots were stored at −80 °C until proteomic profiling. Samples were collected across four collection dates spanning October 2023 to January 2024 (sample-level metadata in results/tables/sample_qc.csv). Sibling carrier-status genotyping is currently underway; comprehensive dose-response analysis is deferred pending these results. All samples were collected after obtaining consent under the Northstar Review Board #NB200141.

#### 1.2 COMBINEDBrain matched controls

Eighteen pediatric plasma samples were selected from the general donor pool of the COMBINEDBrain proteome resource^11^ to serve as cross-cohort controls, matched by exact sex and by age within a ±2-year window relative to each FAM177A1 patient, yielding three controls per patient. COMBINEDBrain samples were profiled on SomaScan v5.0 as part of the broader COMBINEDBrain dataset, on plates separate from the FAM177A1 cohort plate, and were delivered with SomaLogic’s sample-level ANML normalization applied. All samples were collected after obtaining consent under the Northstar Review Board #NB200141.

#### 1.3 Integrated dataset summary

The integrated analytic dataset comprises 33 plasma samples (15 FAM177A1 cohort samples profiled on SomaScan v4.1; 18 COMBINEDBrain control samples profiled on SomaScan v5.0). In the FAM177A1 dataset, 7,161 human protein-targeting aptamers were retained after platform-level ColCheck filtering. Because the two cohorts were profiled on different assay versions, the datasets were joined on gene symbol rather than aptamer identifier. For analyses operating at the gene rather than aptamer level, genes measured by more than one aptamer were summarized by computing each aptamer’s mean signal across all samples and selecting the single highest-mean aptamer to represent that gene (a max-mean-aptamer-per-gene rule), yielding 6,241 unique Entrez gene symbols measured in both the FAM177A1 and COMBINEDBrain datasets.

### 2. Quality control

Sample-level quality control followed the SomaLogic-recommended pipeline. Hybridization normalization (HybNorm) and median-signal normalization (medNorm) checks were applied to every sample; all 33 samples passed both filters and were retained for downstream analysis. Feature-level quality control used the per-aptamer ColCheck flag, with PASS-flagged aptamers retained, yielding approximately 7,161 human protein-targeting aptamers. The delivered SomaScan v4.1 matrix (7,596 aptamers prior to human/ColCheck subsetting) contained no missing values across any aptamer or sample (no sub-LOD flags or dropouts remained after ANML QC); accordingly, no imputation or missingness-based analyte filtering was applied. A variance-partition analysis of the integrated 33-sample matrix identified cohort source as the primary source of variance (Supplementary Figure S1c, d). This reflects the confounding of biological group and analytical batch inherent to this cross-cohort design, as patients and controls were profiled on separate plates at different times. This finding motivates the credibility framework described in §3.3, which is designed to evaluate signals against this confound rather than to remove it by batch correction. [Vendor protocol citation and full HybNorm/medNorm parameters to be supplied in the Supplementary Methods.]

### 3. Statistical analyses

#### 3.1 Cross-cohort differential-expression methods compared

We compared five cross-cohort differential-expression methods on the integrated 33-sample matrix, applying a uniform shortlist threshold of Benjamini–Hochberg false-discovery rate (BH-FDR) below 1% combined with an absolute log2 fold change above 1. The five methods were as follows. (i) limma: a linear model with empirical-Bayes variance shrinkage, fit with cohort source as a covariate^12^. (ii) Mixed-effects: a per-gene linear mixed model of the form y ∼ group + sex + age + (1 | cohort_source), treating cohort source as a random intercept^13^. (iii) ComBat + limma: empirical-Bayes batch correction (ComBat) using cohort source as the batch variable, followed by limma differential expression^14^. (iv) Remove Unwanted Variation (RUV): factor-analytic correction using 18 housekeeping proteins (ALB, TF, B2M, GAPDH, and related stable plasma analytes) as negative controls^15^. (v) T4 cohort-balanced permutation: an exact (exhaustive) permutation scheme described in detail in §3.2.

The five methods returned shortlists that varied by more than three orders of magnitude on the same data (Supplementary Figure S2a): RUV returned 1,693 hits, limma 965, the T4 cohort-balanced permutation 994, mixed-effects 133, and ComBat exactly one. These divergent results are not tuning failures but a predictable consequence of the design: because biological group is perfectly collinear with analytical batch (every patient in one cohort/plate set, every control in the other), any batch-correction method must either remove the disease signal along with the batch signal (ComBat’s single surviving hit) or, if it corrects less aggressively, leave the batch axis dominating the shortlist (RUV’s 1,693 hits). No choice of correction strength resolves this, because the group and batch axes are mathematically indistinguishable to a method that sees only expression and a batch label. This is precisely why a combined-evidence framework, which brings in orthogonal within-cohort and dose-response information the batch-correction methods cannot access and is required rather than optional. Pairwise Jaccard overlap across the five raw shortlists was low (median pairwise Jaccard reported in Supplementary Table S2). Because neither over- nor under-correction produced a shortlist suitable for orthogonal validation, we developed the combined-evidence credibility framework defined in §3.3.

#### 3.2 T4 cohort-balanced exact permutation

The T4 cross-cohort effect estimate used a within-matched-set label permutation designed so that, under the null, the patient label can only fall on a COMBINEDBrain control within the same matched set (one patient plus three sex- and age-matched controls), so the cohort-source signature cancels by construction. For each protein we computed the observed patient-versus-control mean difference, then enumerated all 3^6 = 729 possible cohort-balanced permutations of the patient label within the matched sets (three matched controls per set, six sets), recomputing the mean difference for each. Because the permutation space is small and finite, we evaluate it exhaustively rather than by Monte Carlo sampling, giving an exact permutation test with an honest resolution floor of 1/(729+1) ≈ 1.4×10⁻³. The per-protein two-sided permutation p-value was defined as the fraction of permuted statistics at least as extreme as the observed statistic, and was adjusted across all tested proteins using the Benjamini–Hochberg false-discovery-rate procedure. Critically, permutation is confined within matched sets rather than across the full sample: the patient label is never exchanged across the cohort/batch boundary, so each permuted dataset preserves the same one-patient-among-matched-controls structure and therefore the same cohort-source composition as the observed data. The null distribution thus shares the variance structure of the observed comparison and does not conflate the group contrast with the batch contrast. The implementation is provided in scripts/08_permutation_T4.R, with random seed 2026.

#### 3.3 Three-axis credibility framework

Because no individual cross-cohort method produced a shortlist suitable for orthogonal validation under the observed batch-equals-group confound (§3.1), we evaluated candidate proteins against three orthogonal lines of evidence before scoring them on a combined credibility scale. The three axes are designed so that each axis carries an independent failure mode for batch artifact: cross-cohort axes are vulnerable to plate-date confounding, within-cohort axes use only within-FAM177A1 samples and so are immune to cross-cohort plate effects, and the heterozygote-intermediate axis uses obligate-carrier biology as an internal dose probe.

Axis 1 — T4 cross-cohort effect. For each protein we retained the T4 effect estimate (§3.2) and its BH-adjusted permutation p-value. The Axis 1 hard filter required BH-adjusted p below 1% and absolute log2 fold change above 1.

Axis 2 — Within-cohort age-residualized effect. Using only the FAM177A1 cohort, we fit a per-protein ridge-regularized age regression of the form y = β□ + β_age · age on the nine unaffected samples (three siblings plus six parents), with ridge penalty λ = 1 chosen specifically to stabilize the age slope given the small (n = 9) and non-uniform age distribution of the unaffected samples, which cluster into an adolescent-sibling group and an adult-parent group. The ridge penalty shrinks the fitted age slope toward zero, so that a poorly-constrained slope arising from this bimodal distribution cannot drive large residualization corrections; framework outputs were confirmed to be stable across a range of λ values (parameter sensitivity, Supplementary Figure S2b). Each patient sample was then residualized against the age-adjusted unaffected expectation to yield a per-protein patient-versus-unaffected effect that is independent of the COMBINEDBrain control cohort and therefore independent of cross-cohort plate-date batch. The Axis 2 hard filter required sign-concordance with the Axis 1 T4 estimate. We note as a limitation that age residualization on a small, bimodally-distributed sample cannot fully separate age from disease effects; Axis 2 is therefore used as one of three converging lines of evidence rather than as a standalone effect estimate.

Axis 3 — Heterozygote-intermediate (HetInt) dose score. For each protein we positioned the obligate-carrier parents on the patient-to-control expression scale using the score HetInt = (mean(parents) − mean(patients)) / (mean(controls) − mean(patients)). A HetInt near 0.5 indicates parent expression intermediate between patient and control, consistent with a classic autosomal-recessive dose response; a HetInt near 1 indicates parent expression at control levels, consistent with a penetrance-style or non-dose pattern; a HetInt near 0 indicates parent expression at patient levels, which we treat as suggestive of a cohort artifact; HetInt values below 0 or above 1.5 fall outside the dose range and are treated as non-dose. The Axis 3 hard filter clipped HetInt to the closed interval [0, 1]; values at or above 0.1 contributed positively to the credibility score.

Combined credibility score and tier definitions. For each axis we z-scored its per-protein summary statistic across all proteins that survived the Axis 1 and Axis 2 hard filters, the BH-adjusted T4 effect size for Axis 1, the age-residualized within-cohort effect size for Axis 2, and the HetInt dose ratio for Axis 3, then defined the combined credibility score as the mean of the three z-scores. Tier 1 candidates were defined as proteins meeting all of: BH-adjusted T4 p below 1%, sign-concordance between Axis 1 and Axis 2, absolute within-cohort log2 fold change above 1, and HetInt at or above 0.2. Tier 2 relaxed the within-cohort effect-size and HetInt thresholds to 0.5 and 0.1 respectively. Tier 3 retained only the sign-concordance requirement and is reported for completeness; no Tier 3 candidates entered the orthogonal-validation prioritization downstream.

#### 3.4 Parameter sensitivity of the credibility framework

The framework’s two principal tunable parameters are the ridge penalty λ used in the Axis 2 age regression and the HetInt threshold used in Axis 3. To verify that the Tier 1 membership is not sensitive to specific choices of these values, we re-ran the full credibility pipeline across a grid of ridge penalties λ□{0.1, 1, 10} crossed with HetInt thresholds varied by ±0.1 around the operating point of 0.2. For each grid cell we recorded the resulting Tier 1 set and computed pairwise Jaccard overlap against the operating-point Tier 1 set. The chosen ridge penalty λ = 1 lies in the centre of the standard small-sample range (Hoerl, 1970); the threshold sweep magnitude reflects operational round-off rather than a strong prior. Outputs of the parameter sweep are summarized in Supplementary Figure S2b.

#### 3.5 Collection Site batch-matched control comparison

A sample-level robustness analysis targeting the batch-equals-group confound directly was performed as a confirmatory layer external to the three-axis credibility framework. The analysis evaluates whether the FAM177A1 Tier 1 result is preserved when patient samples are compared to a non-overlapping panel of COMBINEDBrain controls drawn at the same Collection Site as the patient samples, which is the strongest practical proxy for shared pre-analytical batch in the absence of plate identifiers for the broader COMBINEDBrain dataset.

Plate context. All 15 FAM177A1 samples were run on a single SomaScan v4.1 plate (PlateId PLT29727; PlateRunDate 2024-02-16); the 18 age- and sex-matched COMBINEDBrain controls used in Axis 1 were run on separate plates, on SomaScan v5.0, within the broader COMBINEDBrain SomaScan dataset.

Collection Site control panel construction. Collection dates for the FAM177A1 patients were extracted from the project demographics record (Supplementary Data S5; data/Patient_Demographics.xlsx, sheet ’Refined subject demographics’): Family A patients were drawn on 2023-10-29 (n = 2), Family B patients on 2024-01-05 (n = 2), and Family C patients on 2023-10-12 (n = 2). Collection dates for the broader COMBINEDBrain donor pool were extracted from a curated SomaScan controls metadata sheet (2026-06-16 Somascan controls.xlsx) containing 35 donors with full datetime timestamps. Donors were cross-linked to the COMBINEDBrain master metadata (proteomics_2026/sample_metadata.csv) on SubjectID and filtered to AffectedControl equal to ’Control’. This procedure yielded seven true Controls drawn at the same Collection Site as the Family A or Family C patients, allowing a ±1-day window to capture the 2023-10-12 to 2023-10-13 collection interval during which the SomaLogic donor batch was assembled. Family B (2024-01-05) had no overlapping COMBINEDBrain Controls in this metadata sheet and was not represented in this analysis.

Independence from the original matched controls. The seven Collection Site Controls are non-overlapping with the 18 age- and sex-matched COMBINEDBrain Controls used in Axis 1 (zero shared SubjectIDs); this independence is required for the panel to function as an orthogonal comparator.

Gap-versus-gap comparison. For each Tier 1 candidate we computed the patient-to-control gap as the median log2 RFU of the comparator group minus the median log2 RFU of the six FAM177A1 patients. Two gaps were computed per candidate: one against the 18 matched COMBINEDBrain controls used in Axis 1, and one against the seven Collection Site true Controls. Per-comparison significance was assessed with the two-sided Mann–Whitney U test (scipy.stats.mannwhitneyu; equivalently R wilcox.test). Per-candidate concordance was scored both as sign-concordance of the two gaps (sign(gap_matched) == sign(gap_samedate)) and as the ratio gap_samedate / gap_matched; a ratio close to 1 indicates that the patient-to-control gap is preserved when the comparator panel is matched at the Collection Site level, whereas a ratio substantially below 1 would indicate that a fraction of the matched-control gap reflects plate-run-date batch.

Tier 2 Site-matched promotion criteria. The Collection Site comparison was extended to all 31 Tier 2 candidates as a robustness layer for the validation reader. A Tier 2 candidate was flagged as a Site-matched promotion candidate when it met four conjunctive criteria: (i) sign-concordant patient-to-control gap between the matched (n = 18) and Collection Site (n = 7) control panels; (ii) gap ratio (gap_samedate / gap_matched) in the closed interval [0.8, 1.2]; (iii) Mann–Whitney U p-value against the Collection Site panel below 0.10; and (iv) absolute Site-matched gap of at least 1.0 log2 RFU. The interval [0.8, 1.2] for criterion (ii) mirrors the ’preserved’ band used for the Tier 1 robustness annotation in Supplementary Figure S3a and excludes candidates whose matched-control gap is more than 20% inflated or attenuated by the plate-run-date axis. The p-value threshold of 0.10 for criterion (iii) is intentionally permissive given the small Collection Site panel (n = 7); significance at the 0.05 level was not required because the analysis is a confirmatory robustness layer rather than a discovery axis. Criterion (iv) excludes candidates with vanishingly small Site-matched gaps (absolute gap below 1.0 log2 RFU) for which the ratio is numerically unstable. Promotion flags are not added to the three-axis credibility score, and the Tier 1 and Tier 2 definitions are unchanged by this analysis.

Pipeline and reproducibility. Match-table construction is implemented in scripts/15_samedate_axis.R; the FAM177A1 panel-versus-panel sanity analysis is in scripts/15_samedate_sanity.R; the Tier 1 extension is in scripts/15b_samedate_sanity_tier1.R; the Tier 2 promotion analysis is in scripts/15c_samedate_sanity_tier2.R. Output tables include results/tables/axis4_match_table.csv, results/tables/samedate_true_controls.csv, results/tables/fam177a1_sanity_groups.csv,results/tables/fam177a1_sanity_summary.csv,results/tables/tier1_samedate_sanity.csv, and results/tables/tier2_samedate_sanity.csv.

### Limitations

Three limitations apply to the Collection Site analysis and are declared here to preempt reviewer concern. First, the Collection Site Control panel is small (n = 7) and skewed female (all seven donors are female), reflecting the demographic composition of the COMBINEDBrain donor pool drawn on the FAM177A1 collection dates; this limits the analysis to comparators that match the female-dominant FAM177A1 patient subset. Second, the seven Collection Site Controls have their own non-FAM177A1 disease cohorts of origin (TBRS, DLG4, PWS, SYNGAP1), which is unavoidable given the structure of the COMBINEDBrain donor pool; a Control flag in the COMBINEDBrain metadata indicates that the donor was drawn as a healthy comparator within that cohort’s collection, rather than as an affected case. Third, this analysis is presented as a confirmatory batch-matched validation comparison and not as a fourth credibility axis; the three-axis credibility framework defined in §3.3 is unchanged.

### 4. Cross-reference with orthogonal datasets

Paired blood RNA-sequencing data were available for two of the six FAM177A1 patients (Family A) at the time of this analysis; cross-reference of these RNA-seq profiles against the Tier 1 candidate set is treated as orthogonal transcript-level support and is reported in §Results. Our Tier 1 candidate list was additionally reviewed for consistency against publicly shared preliminary findings from the patient community (Perlara, 2024). Additional cross-references against public proteomic disease atlases will be added as those datasets become available.

### 5. Reproducibility

All analysis code is maintained in a project Git repository and will be made publicly available at the time of manuscript submission. R version, Bioconductor release, and the versions of all key analysis packages (limma, sva, RUVSeq, lme4, glmnet, scipy) are listed in Supplementary Methods §S2. All permutation analyses use random seed 2026. The tables underlying every figure in the main text and the supplement are deposited in results/tables/, and all figures in this manuscript are regenerable end-to-end from the deposited tables by the build script manuscript/code/make_figures.py.

## Results

We assembled a 33-sample plasma proteomic dataset comprising the FAM177A1 study cohort (15 samples across three unrelated families: six affected patients with biallelic FAM177A1 loss-of-function variants (one variant on each allele, in trans), three unaffected siblings, and six unaffected obligate-carrier parents) and 18 age- and sex-matched pediatric controls from the COMBINEDBrain proteome resource (Ramirez et al) (33 samples total; Figure 1a). The FAM177A1 cohort was profiled on SomaScan v4.1 and the COMBINEDBrain controls on SomaScan v5.0; the integrated matrix contains 6,241 unique Entrez gene symbols measured in both datasets. Sibling carrier status was not available for this analysis and is being confirmed (see Limitations). Because the patient and control samples were processed separately, the largest source of variation in the data was which cohort a sample came from rather than disease status (Supplementary Figure S1c, d), the central analytic challenge this study had to work around. The approach described below was built to distinguish true disease signal from this cohort effect; full methodological detail is in Methods §2–§3

**Figure 1.**
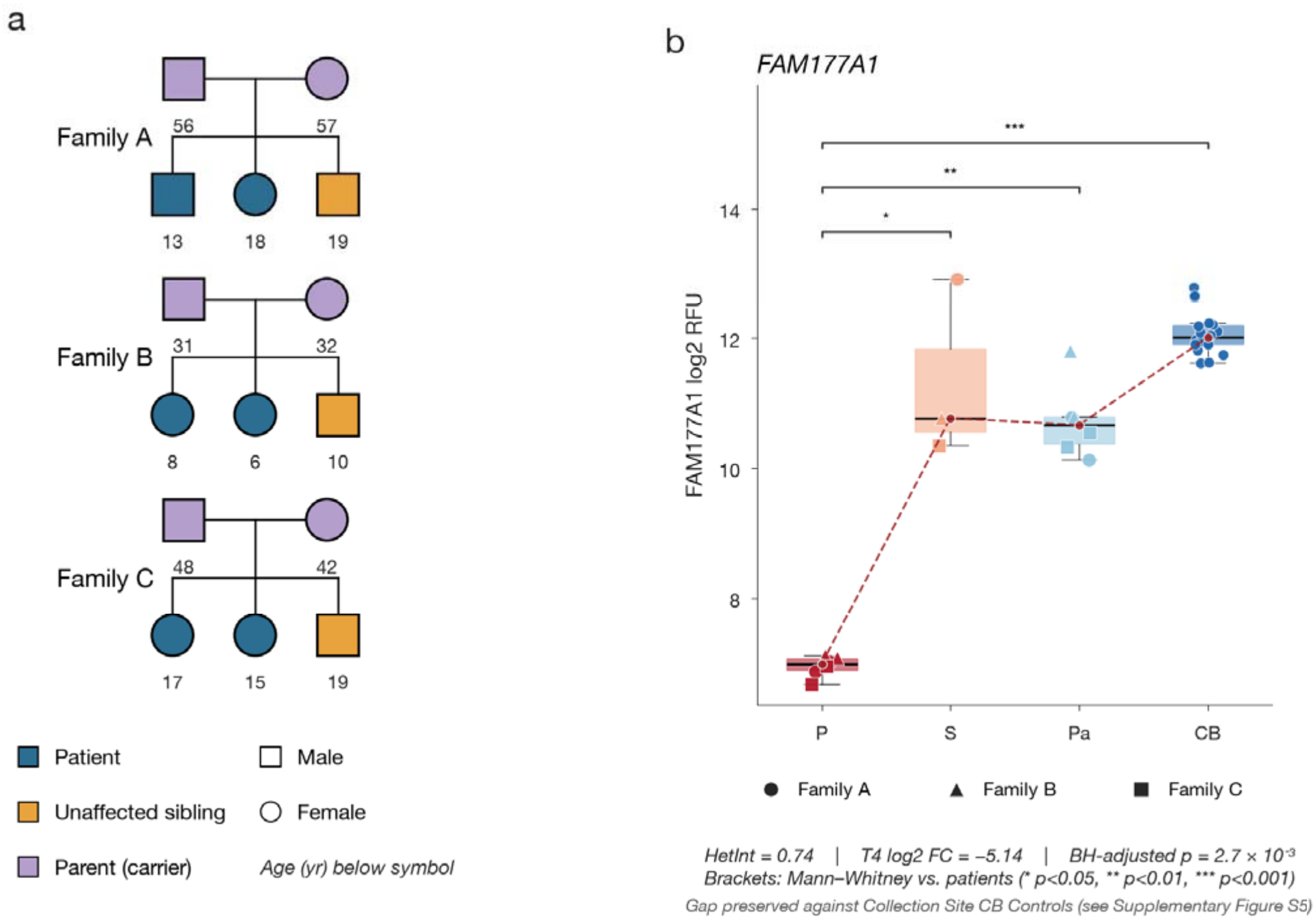
**Cohort design and observational FAM177A1 plasma protein pattern.**(a) Trio sample design across three families (Family A, Family B, Family C): 6 affected patients, 3 unaffected siblings, 6 unaffected parents (15 samples total). Symbols follow standard pedigree conventions; color fills indicate affected status; ages (years) appear below each symbol. The integrated dataset adds 18 age- and sex-matched COMBINEDBrain pediatric controls (33 samples total). (b) FAM177A1 plasma protein levels (log2 RFU) across the four sample groups: Patient (P), Unaffected sibling (S), Parent (Pa), COMBINEDBrain control (CB). Dots overlay each box and are shape-coded by family (circle = A, triangle = B, square = C); the dashed red line connects group medians. Pairwise brackets show Mann–Whitney U significance (* p < 0.05, ** p < 0.01, *** p < 0.001). The pattern — patient depletion, parents and siblings intermediate, CB controls highest and is consistent with an autosomal-recessive dose response and reproduces across all three families. This is presented as observational; credibility evaluation follows in Figures 2–4. Effect-size summary appears in the lower margin. A sample-level batch-matched comparison against seven COMBINEDBrain Controls drawn at the same Collection Site as the Family A and Family C patient samples confirms the patient-to-control gap is not driven by plate-run-date (Supplementary Figure S5). CB, COMBINEDBrain; RFU, relative fluorescence units.

FAM177A1 itself showed a striking and observationally consistent pattern across the four sample groups (Figure 1b). Patient plasma was depleted approximately 35-fold relative to COMBINEDBrain controls (median log2 RFU ≈ 7.0 vs. 12.0). Unaffected siblings and obligate-carrier parents showed intermediate values (median log2 RFU ≈ 10.7), and the same monotonic patient to sibling to parent to COMBINEDBrain trajectory reproduced across all three families. Patient FAM177A1 levels were significantly lower than each comparator group (sibling p < 0.05; parent p < 0.01; COMBINEDBrain p < 0.001; pairwise Mann–Whitney U). The dose-response pattern is consistent with an autosomal-recessive model, but at this stage we treat it as observational; the credibility framework below evaluates it against the batch-equals-group alternative. Family-level inspection (Figure 1b, shape-coded dots) shows Family A patients trending toward lower median FAM177A1 than Family B or C. This is consistent with the underlying biology: Family A patients are older teens (ages 13 and 18) carrying one missense and one protein-truncating variant, whereas Families B and C are younger children carrying two protein-truncating variants in trans. Family-specific genotype and age both shape expression magnitude; the per-family direction is conserved across all three families.

Five standard analysis methods, each applied to the same data, produced candidate lists ranging from 1 to 1,693 proteins, a roughly thousand-fold difference (Figure 2b; Supplementary Figure S2a). Because widely used methods disagreed this much on identical data, no single list could be trusted on its own. This motivated the combined-evidence approach described next, which asks whether a protein is supported by several independent lines of evidence rather than by any one method.

**Figure 2.**
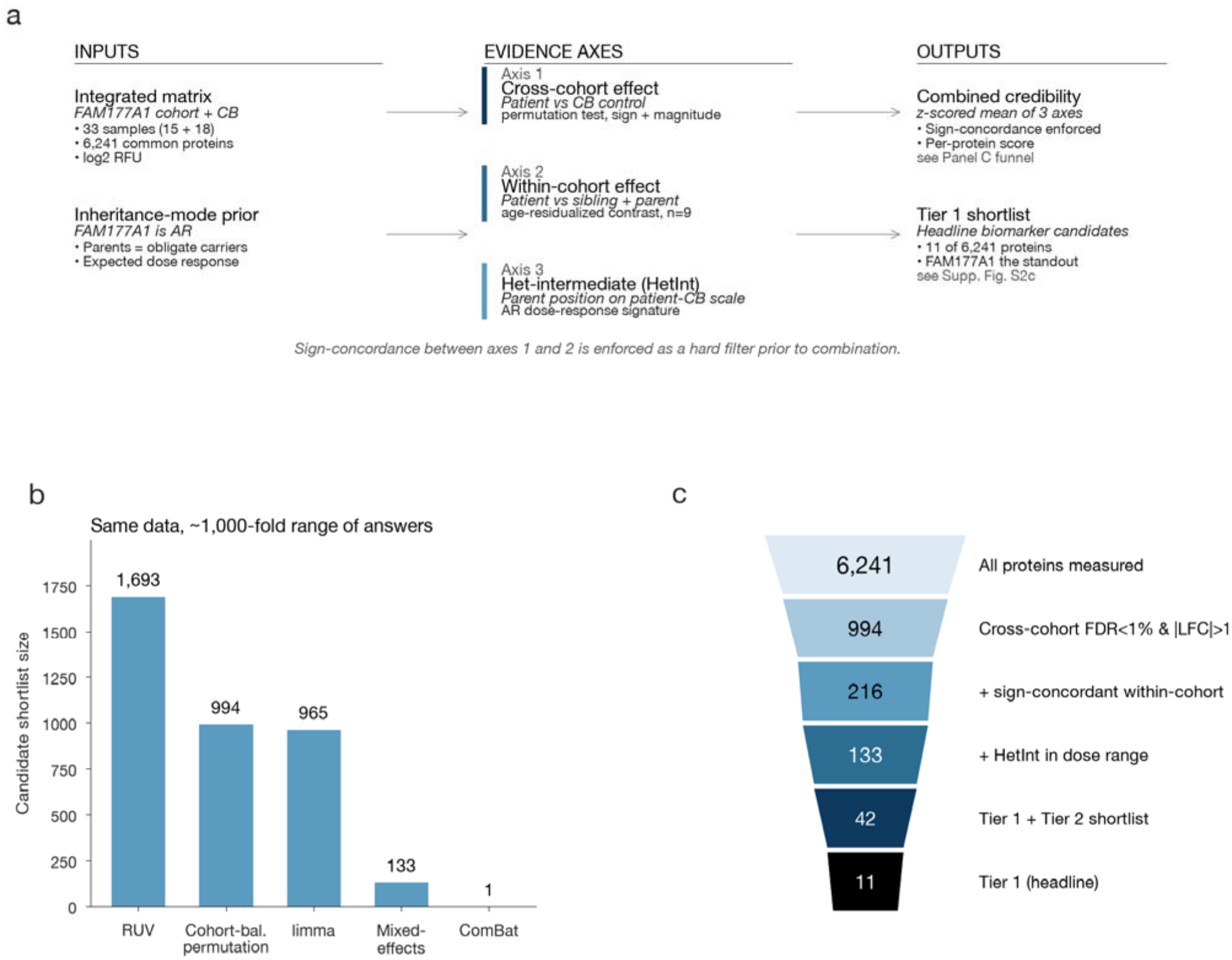
**The three-axis credibility framework**. (a) Workflow: the integrated matrix and autosomal-recessive inheritance prior feed three independent evidence axes (cross-cohort T4 effect, within-cohort age-residualized effect, and heterozygote-intermediate dose score), combined into a per-protein credibility score. (b) Method divergence: five standard cross-cohort differential-expression methods return shortlists spanning ∼1,000-fold (RUV 1,693 to ComBat 1) on the same data, motivating a combined-evidence approach. (c) Filtration funnel from 6,241 common proteins to the 11 Tier 1 candidates. Schematic of the framework’s three independent axes of evidence. Axis 1 (T4): cohort-balanced exact permutation (all 729 cohort-balanced label assignments) comparing 6 FAM177A1 patients to 18 COMBINEDBrain matched controls; provides cross-cohort statistical power but inherits the batch-equals- group confound. Axis 2 (Within-cohort): age-residualized patient-vs-(siblings+parents) contrast within the FAM177A1 cohort (n=9 unaffected family members); provides cohort honesty but is underpowered. Axis 3 (HetInt): position of obligate-carrier parents on the patient-to-COMBINEDBrain expression scale; a real autosomal-recessive biomarker shows parents intermediate (∼0.5), whereas cohort artifacts show parents indistinguishable from patients (∼0). Combined credibility = z-scored mean of the three axes, with sign concordance between Axis 1 and Axis 2 enforced as a hard filter. Tier definitions appear in Methods.

We therefore scored each protein on three independent lines of evidence (Figure 2): whether it differs between patients and controls, whether it tracks with disease within the affected families, and whether obligate-carrier parents show the intermediate levels expected for a recessive gene-dose effect. Proteins supported across these lines were ranked into tiers of confidence. The scoring rules are defined in Methods §3. The screen yielded 42 proteins, ranked into 11 higher-confidence (Tier 1) and 31 lower-confidence (Tier 2) candidates (Figure 3a). FAM177A1 stood apart as the single strongest protein by both patient-vs-control and within-family measures (Figure 3b). Apart from FAM177A1, we present these proteins as candidates that warrant confirmation with an independent assay (targeted mass spectrometry or immunoassay), not as established biomarkers; with only six patients, the study is not powered to make stronger claims.

**Figure 3.**
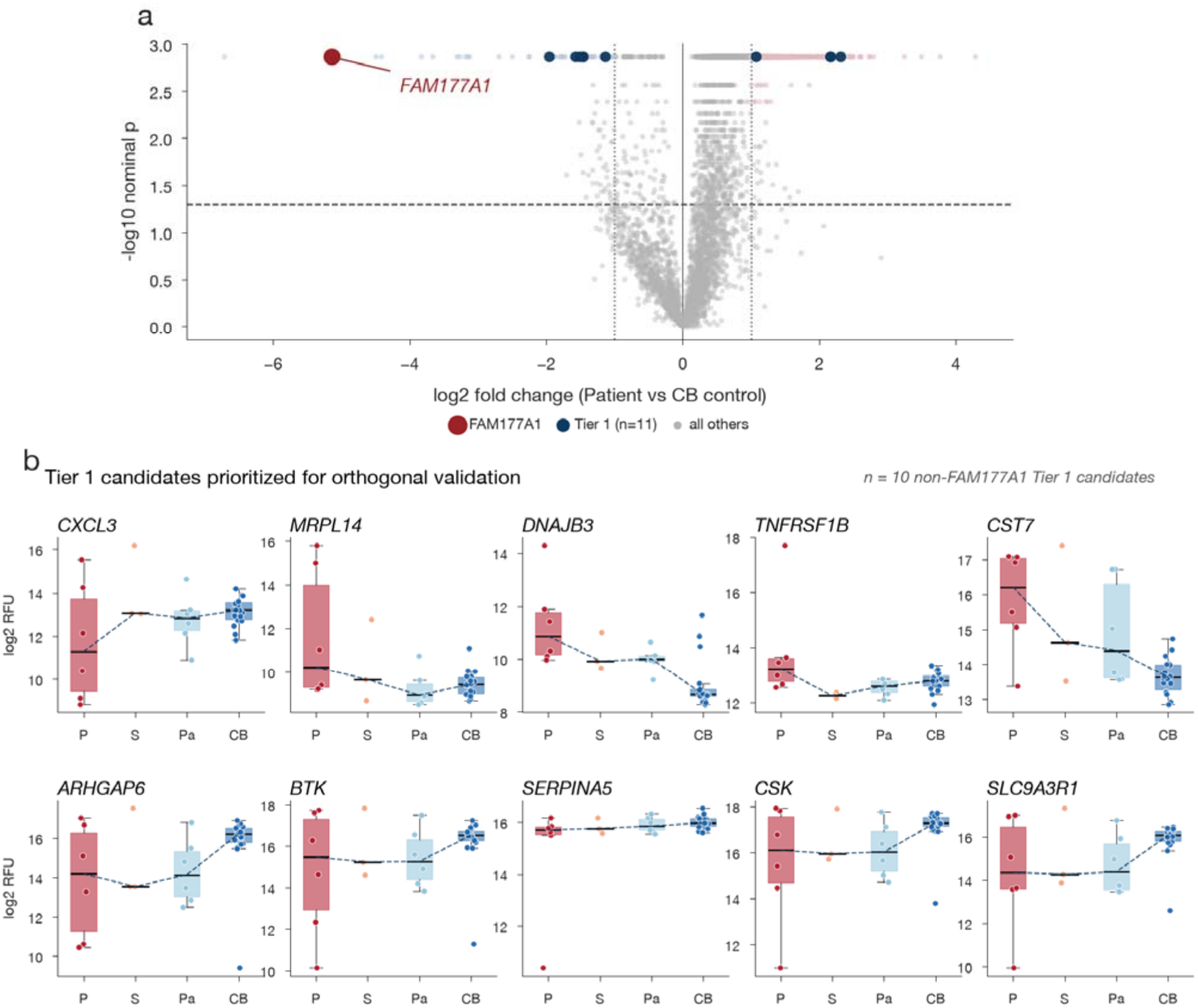
Filtration funnel and tier-colored volcano. (a) Filtration cascade: from 6,241 proteins in the common gene space, 994 pass T4 at FDR<1% and |log2 fold change|>1; 217 also show sign-concordant within-cohort effects; 133 have valid HetInt (≥0.1); 42 reach Tier 1 + Tier 2; 11 reach Tier 1. The T4 statistic is an exact permutation test over all 729 cohort-balanced label assignments, giving a resolution floor of 1/(729+1) ≈ 1.4×10⁻³; proteins at this floor (including FAM177A1) plot at a shared −log10 p ceiling of ∼2.86 on panel b, which reflects the exact-test resolution rather than tied significance, and these floor points are marked accordingly. Each stage shows the count remaining and the percent filtered. (b) The same proteins on the T4 volcano (x: log2 fold change, y: −log10 nominal p), colored by tier: Tier 1 (orange), Tier 2 (teal), Tier 3 (gray-blue), T4-significant but rejected (gray). FAM177A1 (red) is the most extreme. Tier 1 candidates are scattered across the cross-cohort effect-size range, demonstrating that the framework selects based on multi-axis credibility, not by effect-size cherry-picking.

### Candidates track FAM177A1 in a consistent, dose-like pattern

The 42 candidates share a consistent expression pattern that steps in order across patients, unaffected siblings, carrier parents, and controls (Figure 4a). FAM177A1 shows the steepest step from patient to control levels; the other Tier 1 candidates follow the same direction more modestly, and the Tier 2 candidates show the same overall trend, though weakly given the small cohort. The heatmap (Figure 4b) shows the same pattern: lowest in patients and rising toward control levels, with siblings and parents in between. FAM177A1 ranked first by both the patient-vs-control and within-family measures and showed the intermediate carrier levels expected for a recessive gene-dose effect. Its combined-evidence score (8.75) was far above the ten other Tier 1 candidates (1.5–3.4; Supplementary Figure S3a). This lead did not depend on the carrier-dose criterion, FAM177A1 was already top-ranked on the two independent effect measures alone.

**Figure 4.**
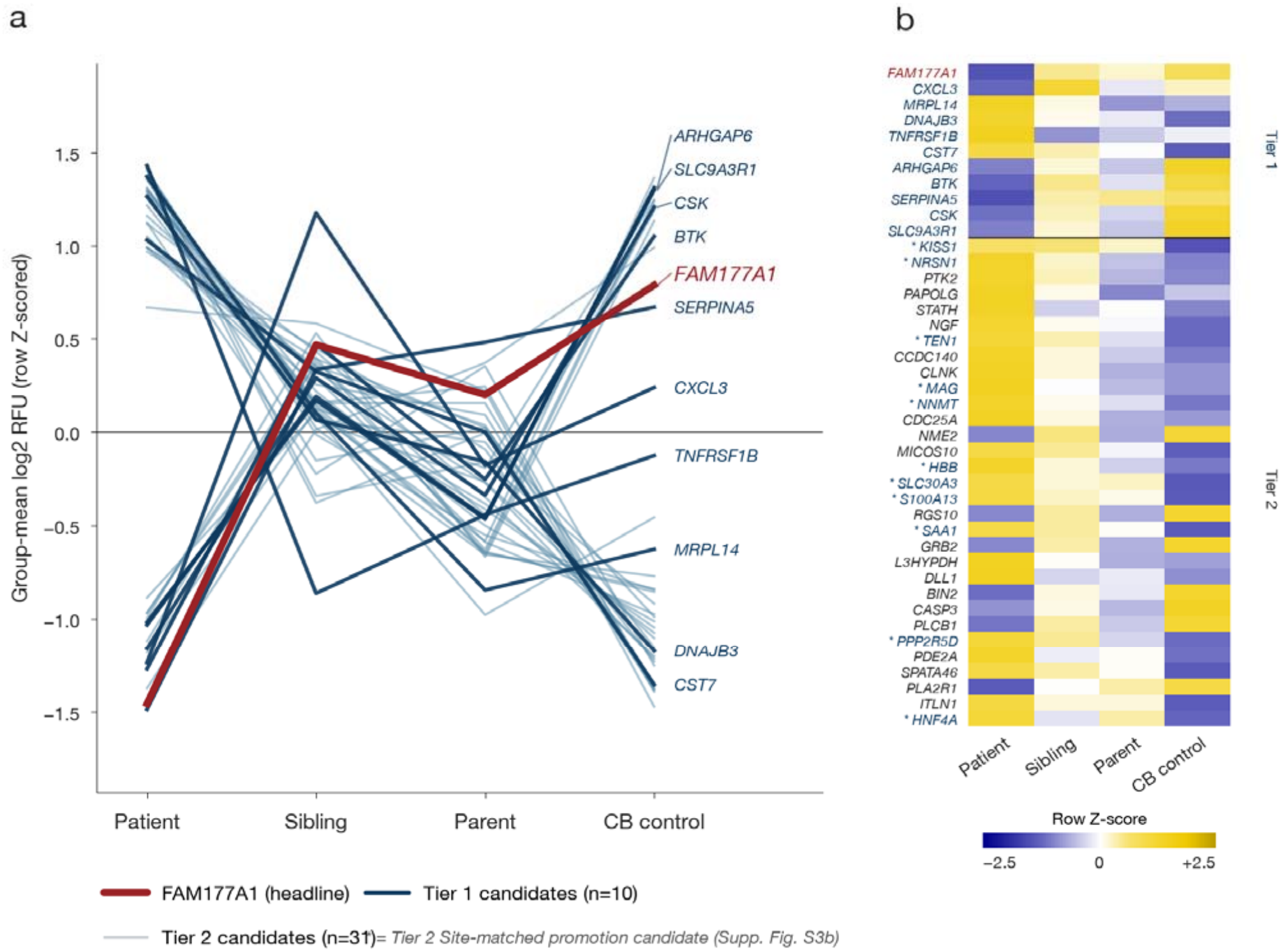
Credibility framework candidate landscape. Joint view of the 42 credibility-framework candidates (11 Tier 1 + 31 Tier 2). (a) Profile plot of group-mean log2 RFU (row z-scored) across the patient to sibling to parent to CB trajectory. FAM177A1 highlighted in red; Tier 1 candidates in navy; Tier 2 candidates in pale grey. FAM177A1 traces the steepest monotonic patient-to-CB recovery; other Tier 1 candidates share the direction with smaller magnitudes. (b) Group-mean expression heatmap for the same 42 proteins, ordered by tier (Tier 1 block above, Tier 2 below). Colormap: Proteins in dark blue with no asterisks are the other 10 Tier 1 proteins, while proteins labeled in dark navy with asterisks are the 11 Tier 2 candidates that matched the site-matched promotion evaluation. Black labeled proteins are the remaining 20 proteins in Tier 2 which did not pass the site-matched evaluation. For example, darkblue4 to white to gold2 (R color names), where dark blue indicates depletion and gold indicates elevation relative to the row mean. The Tier 1 block shows the expected inverse pattern, depleted in patient, recovering toward CB control. Per-protein effect sizes appear in Supplementary Figure S3.

This stepwise pattern is what a true FAM177A1 dose-dependent marker should look like. Because one of the three evidence criteria explicitly favors proteins with intermediate carrier levels, the dose-like ordering is partly built in by that criterion. Two checks argue it is not merely circular, however: the two other criteria, which know nothing about carrier levels independently rank FAM177A1 first, and removing the carrier-dose criterion entirely leaves the lead unchanged and widens the list rather than shrinking it (Supplementary Figure S7). Full detail is in Methods §3. The complete set of proteins following this stepwise pattern across the full panel is reserved for a follow-up analysis once sibling-carrier genotypes are confirmed (see Limitations).

### A BTK / GRB2 / CSK subnetwork links Tier 1 candidates to immune, CNS, and endocrine biology

To map the functional connectivity of the 42-candidate set, we queried STRING v12 for protein-protein interactions at a combined-score threshold of 0.40 (Supplementary Figure S6); STRING combined scores integrate both experimentally determined and computationally predicted associations, so the network below reflects a mix of validated and predicted interactions and is interpreted as hypothesis-generating. A connected subnetwork of 17 proteins centers on BTK, GRB2, and CSK and includes the Tier 1 members TNFRSF1B and SLC9A3R1 alongside Tier 2 candidates annotated to immune signaling (NGF, CASP3), CNS biology (MAG), and endocrine pathways (KISS1, PLCB1). A separate three-protein cluster (CXCL3, HBB, SAA1) groups acute-phase / hemoglobin-related proteins consistent with inflammation-module annotation in STRING. FAM177A1 itself has no high-confidence within-set STRING interactor at this threshold, consistent with its current sparse annotation in public protein-protein interaction databases. The connected subnetwork therefore describes which Tier 1 and Tier 2 candidates share known functional associations with one another, not which candidates are mechanistically linked to FAM177A1; that biological inference requires independent experimental validation.

### Tier 1 biology profiles concentrate validation priority on FAM177A1, with caveats for several runners-up

Each Tier 1 candidate was annotated against 10 features drawn from public knowledge bases and organized into five biological categories (Figure 5). The categories are Expression (brain expression from GTEx, CNS-enriched from the Human Protein Atlas), Plasma (UniProt signal peptide, plasma detection by HPA or Olink reference panels), Druggability (DrugBank druggable target, OMIM disease association), Pathway (Reactome immune, Reactome neurodevelopmental), and FAM177A1 link (STRING v12 interactor, GTEx cross-tissue co-expression r > 0.4). Per-row category subscores (0 to 2 each) and a Total score (0 to 10) provide a practical score for ordering which candidates to test first, not a ranking of biological importance.

**Figure 5.**
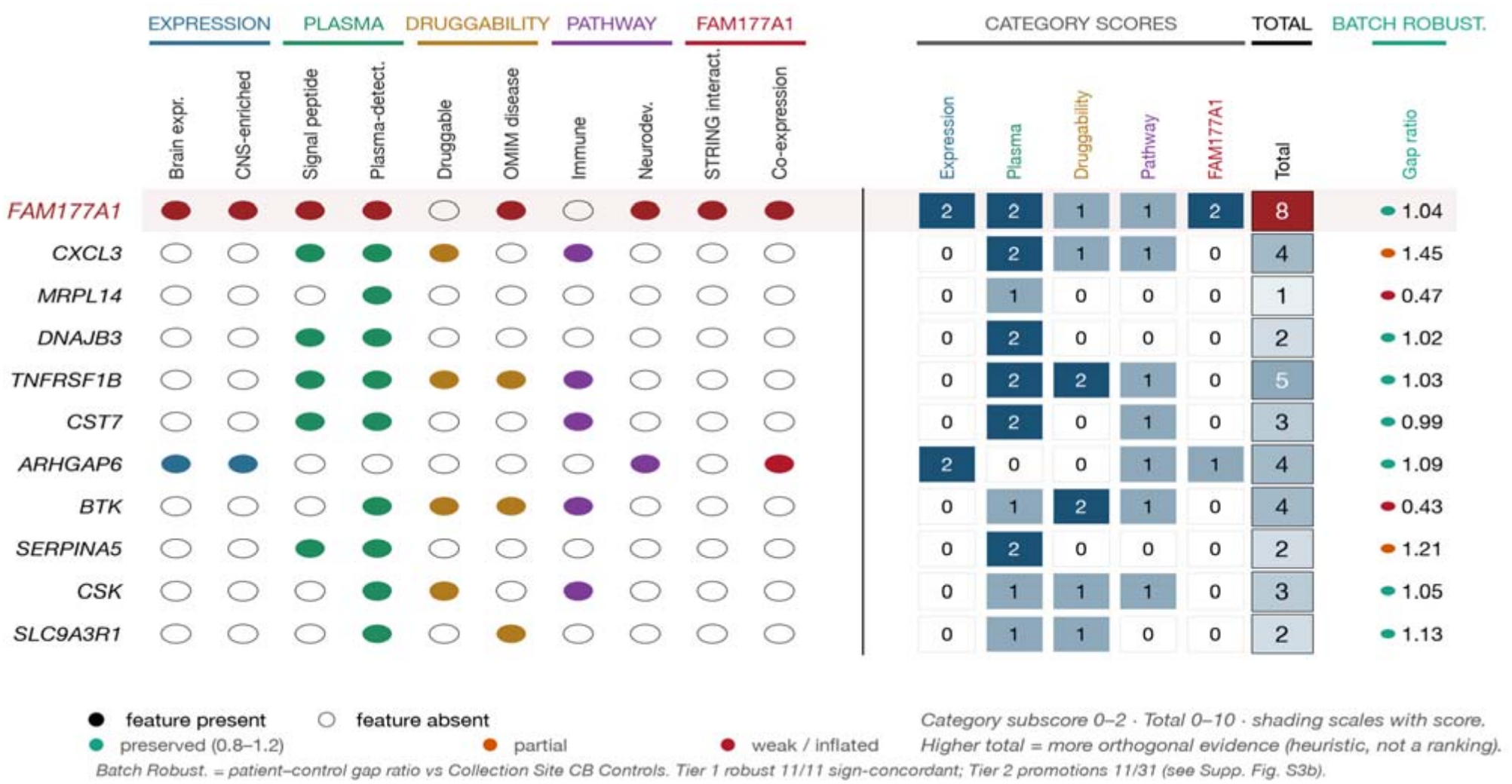
Tier 1 candidate biology and validation prioritization. Closing biology figure. For each of the 11 Tier 1 candidates we score 10 curated features pulled from public knowledge bases, organized into five biological categories (color-banded column headers): Expression (brain expression from GTEx; CNS-enriched from HPA), Plasma (signal peptide from UniProt; plasma-detected from HPA / Olink), Druggability (druggable target from DrugBank; OMIM disease association), Pathway (enriched molecular pathways related to immune function and neurodevelopment from Reactome), and FAM177A1 link (STRING v12 interactor; GTEx cross-tissue co-expression r > 0.4). Filled circles indicate the candidate has the feature in the named source; empty circles indicate absence. The right margin shows per-row category subscores (0–2) and a Total (0–10). FAM177A1 (highlighted) shows the highest Total (8), with strong evidence across Expression, Pathway, and FAM177A1-link categories; TNFRSF1B, BTK, and CXCL3 emerge as biology-rich Tier 1 runners-up. Scores are a heuristic for ordering orthogonal validation experiments (targeted MS or immunoassay), not a biological ranking of disease relevance. The three-axis credibility framework that defined the Tier 1 set is presented as a reusable methodological template in Supplementary Figure S4.

FAM177A1 carries the strongest annotation profile (Total 8 of 10) with positive evidence in four of the five categories: Expression, Plasma, Pathway, and FAM177A1 link. Among the non-FAM177A1 Tier 1 panel, TNFRSF1B is the biology-richest runner-up (Total 5 of 10). TNFRSF1B is a secreted, druggable, OMIM-associated, immune-pathway-annotated target. ARHGAP6 carries a distinct CNS and neurodevelopmental profile (Expression 2 of 2, Pathway 1 of 2 in the neurodevelopmental category) and is a priority candidate for groups prioritizing brain-expressed targets. The remaining seven candidates (CXCL3, BTK, DNAJB3, MRPL14, CST7, SERPINA5, and CSK) each carry a score of 4 of 10 with Plasma-dominant or Druggability-dominant biology profiles.

Two of the higher-confidence candidates carry caveats that should guide how they are validated. ARHGAP6, SLC9A3R1, and CSK show carrier levels that do not fit the expected recessive dose pattern, so their ranking rests on the patient-vs-control and within-family evidence rather than a confirmed carrier-dose signal. TNFRSF1B shows the opposite: its carrier levels sit at or above control values, which is not what a simple FAM177A1 gene-dose effect would predict, so its regulation in this cohort warrants separate study. In addition, two candidates (MRPL14 and DNAJB3) have plasma origins that are biologically unusual and warrant cautious interpretation; we return to this in the Discussion. None of these caveats removes a candidate from the list, but each should be weighed during validation. Suitable orthogonal validation assays for the non-FAM177A1 Tier 1 candidates include targeted mass spectrometry, ELISA, and aptamer-independent immunoassay. The 31 Tier 2 candidates are listed in Supplementary Table S1. The same approach could be applied by other groups working with small, cohort-confounded rare-disease datasets (Supplementary Figure S4).

### Tier 1 list holds against batch and family perturbations; KISS1 emerges as a Tier 2 standout

Several checks confirmed the Tier 1 list is stable (full design in Methods §4; summary figures in Supplementary Figures S2b, S5, and Supplementary Tables S3–S4). FAM177A1 was retained as Tier 1 across every combination of settings we tested (Supplementary Figure S2b) and in every leave-one-family-out run (Supplementary Figure S2c). A negative-control test that shuffled patient labels among unaffected family members returned no Tier 1 hits, confirming the list does not simply reflect family structure.

The FAM177A1 patient-to-control gap was preserved (ratio 1.04) when patients were compared to a non-overlapping panel of seven COMBINEDBrain controls drawn at the same Collection Site as Family A and Family C, rather than to the original 18 matched controls (Supplementary Figure S5). The per-gene gap was sign-concordant in 11 of 11 Tier 1 candidates between the two control panels (median ratio 1.04), establishing that the Tier 1 set is not an artifact of the cohort or sample-timing effect. Two Tier 1 candidates (MRPL14 ratio 0.47; BTK ratio 0.43) showed partially reduced Collection Site gaps and should be prioritized in the orthogonal validation work.

Extending the same Collection Site comparison to the 31 Tier 2 candidates identified 11 with robustness profiles matching Tier 1 criteria (Supplementary Figure S3b, Supplementary Table S4). KISS1 shows the largest patient-vs-control effect among Tier 2 candidates (combined-evidence score 2.63; Collection Site gap −5.10 log2 RFU; ratio 1.01; p = 0.008), but its HetInt of 0.21 sits below the ideal autosomal-recessive dose range (0.3–1.0), and KISS1’s known tissue restriction (testis, placenta, hypothalamus) makes its plasma signal biologically unusual; we therefore flag KISS1 for cautious orthogonal validation rather than as a confirmatory Tier 1 promotion. Five additional candidates carry credibility above the lower Tier 1 bound (NRSN1, TEN1, MAG, NNMT, S100A13), of which MAG (myelin-associated glycoprotein) is biologically notable as a CNS-expressed marker. These Tier 2 candidates are not promoted to Tier 1; the three-axis tiers are unchanged. The Site-matched evidence is reported as an additional layer for the validation reader to weight alongside the per-candidate biology profile in Figure 5.

## Discussion

The most striking finding of this study is the substantial depletion of FAM177A1 protein in plasma from individuals with biallelic loss-of-function variants in FAM177A1. Across six affected individuals from three unrelated families, plasma FAM177A1 levels were markedly lower than those observed in controls, with unaffected carrier parents or siblings exhibiting an intermediate pattern consistent with the expected gene-dosage effect of an autosomal recessive disorder. Together, these findings identify circulating FAM177A1 as a strong candidate blood-based biomarker of FAM177A1-related disorder. The magnitude and consistency of the observed difference are particularly notable given the rarity of the disorder and the small number of affected individuals available for study.

A blood-based marker that reflects the underlying genetic defect could have important implications for the clinical characterization and future study of FAM177A1-related disorder. If validated in larger, independent cohorts, measurement of plasma FAM177A1 could potentially complement molecular diagnosis, provide a readily accessible measure of the biochemical consequences of FAM177A1 loss, and support longitudinal studies of affected individuals. It may also be useful in therapeutic development, where a reproducible and quantifiable marker could help assess whether an intervention changes circulating FAM177A1 levels. However, the present study establishes an association between genotype and measured plasma protein abundance; it does not yet establish the sensitivity or specificity of the marker for clinical diagnosis, its relationship to disease severity or progression, or its suitability as a pharmacodynamic biomarker. These questions will require independent analytical validation and evaluation in larger cohorts with broader clinical characterization.

Beyond the FAM177A1 protein itself, the proteomic analysis identified a group of candidate proteins associated with immune and inflammatory signaling, including TNFRSF1B, BTK, GRB2, and CSK. The recurrence of proteins associated with immune signaling suggests that FAM177A1-related disorder may be accompanied by measurable inflammatory changes in the peripheral proteome. Bruton’s tyrosine kinase (BTK) facilitates B-cell receptor signaling and thereby activates the inflammasome^16^. Growth Factor Receptor-Bound Protein 2 (GRB2) is highly expressed in the human brain and necessary for the formation of the ventricles and cerebrospinal fluid homeostasis^16^. GRB2 and CSK participate in interconnected intracellular signaling networks, while TNFRSF1B is associated with inflammatory tumor necrosis factor signaling^17^. CST7 has been consistently identified in activated neuroinflammation in aging, neurodegenerative diseases, and injury^18^. CXCL3 induces cell migration to promote inflammation across several diseases and was shown to be decreased in the case of individuals affected by FAM177A1 which may be a compensatory mechanism to reduce inflammatory signaling. These findings raise the possibility that altered immune-related pathways contribute to, or reflect, the biological consequences of FAM177A1 deficiency. In addition to known inflammatory mediators, we identified proteins related to impaired mitochondrial function and cellular stress responses, such as mitochondrial ribosomal protein L14 (MRPL14) and DnaJ heat shock protein family (Hsp40) member B3 (DNAJB3)^19^. FAM177A1 deficiency has previously been associated with mitochondrial impairments and imbalanced oxidative stress pathways^4^.

ARHGAP6 was reduced in individuals affected by FAM177A1 Related Neurodevelopmental Disorder (FRND) and is described as functioning as both a “GAP” (or GTP-activating protein) and as a protein that promotes actin remodeling. The reduction of this protein could prevent needed remodeling of actin within muscle cells, for example, which could be related to reduced mobility observed in FRND patients^1^. These proteins should be considered for independent validation using targeted mass spectrometry or an aptamer-independent immunoassays.

In addition to identifying potential plasma-based biomarkers for FAM177A1-related disorder, this work provides a framework upon which to analyze small, rare disease cohorts which often have small sample sizes, collection biases and other environmental confounders. To address this challenge, we used a combined-evidence framework that considered cross-cohort differences alongside within-family comparisons and the expected intermediate protein abundance in unaffected carrier parents. We also evaluated the stability of the candidate findings under alternative analytical settings, leave-one-family-out analyses, and a supplementary comparison with controls collected at the same site and time as a subset of the patient samples. FAM177A1 remained the strongest candidate across these analyses. This approach does not eliminate the limitations of a batch-confounded dataset, nor can it substitute for independent validation. Rather, it provides a structured way to prioritize findings by considering whether they are supported by several complementary observations instead of relying on a single differential-abundance result. Such a framework may be useful to other rare-disease research groups working with small proteomic cohorts and limited access to matched controls.

### Limitations and future directions

Several limitations should be considered when interpreting these results. First, the study included only six affected individuals, reflecting the rarity of FAM177A1-related disorder but limiting the precision and generalizability of the findings. Second, patient and external control samples were processed separately and at different times, meaning that biological group and analytical batch were confounded. Although the family-based analyses, robustness checks, and supplementary collection-site comparison provide additional support for the FAM177A1 finding, they cannot fully remove this concern. Third, protein abundance was measured using an aptamer-based platform, and the specificity of the FAM177A1 signal has not yet been confirmed using an independent analytical method. The carrier-status interpretation of the unaffected siblings also remains incomplete pending genotyping. Finally, the additional candidate proteins have not been established as disease biomarkers and should be interpreted as leads for further investigation.

The immediate priority is to validate plasma FAM177A1 using an independent, aptamer-free assay, such as targeted mass spectrometry or a suitable immunoassay, and to replicate the finding in additional affected individuals and independent control cohorts. Confirming the genotypes of the unaffected siblings will also allow a more complete assessment of the relationship between genotype and circulating protein abundance. Subsequent studies should examine the extent to which plasma FAM177A1 levels vary with clinical phenotype, age, disease course, and treatment exposure. The additional candidate proteins can be evaluated in parallel, with validation prioritized according to the strength of their combined evidence and the feasibility of measuring them independently. Collectively, these steps will help determine whether the marked reduction in circulating FAM177A1 can be developed into a clinically useful biomarker and establish which, if any, of the secondary proteomic findings provide additional insight into the biology of this rare disorder.

---

**Supplementary Figure S1.**
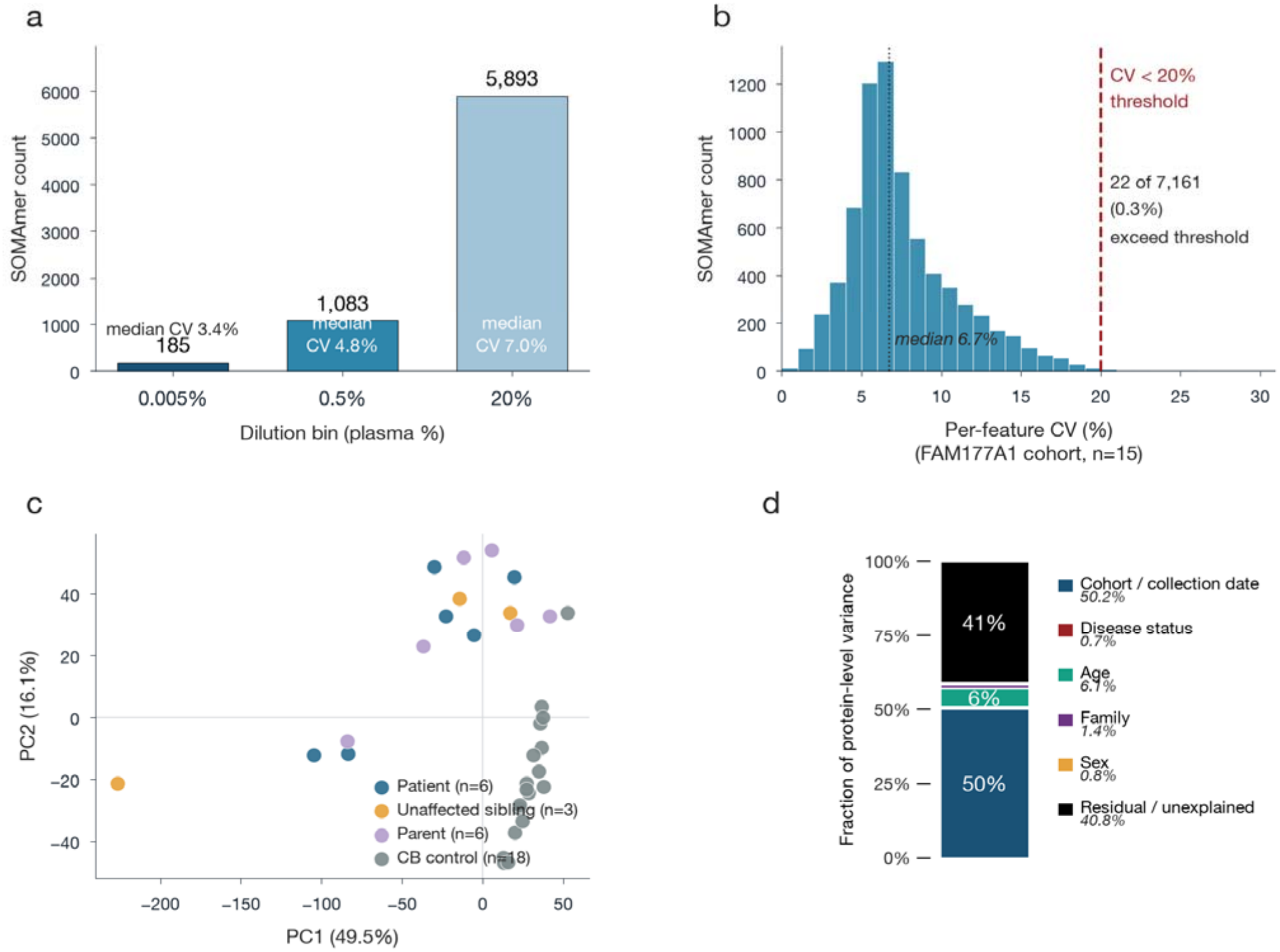
SomaScan QC and variance partition. Quality-control and variance-structure summary for the integrated 33-sample matrix. (a) SOMAmer distribution across the three SomaLogic dilution bins (0.005%, 0.5%, 20% plasma), with median intra-bin coefficient of variation (CV) annotated. (b) Per-feature CV histogram restricted to the FAM177A1 cohort (n = 15); 0.3% of features exceed the CV < 20% threshold and were retained. (c) PCA on the full 33-sample integrated matrix (PC1 49.5%, PC2 16.1%), samples cluster by cohort source rather than by disease status, the batch-equals-group challenge. (d) Variance partition across the 7,161-protein matrix: cohort / collection date dominates (50.2%) followed by residual (40.8%), with disease status, sex, age, and family contributing < 8% combined.

**Supplementary Figure S2.**
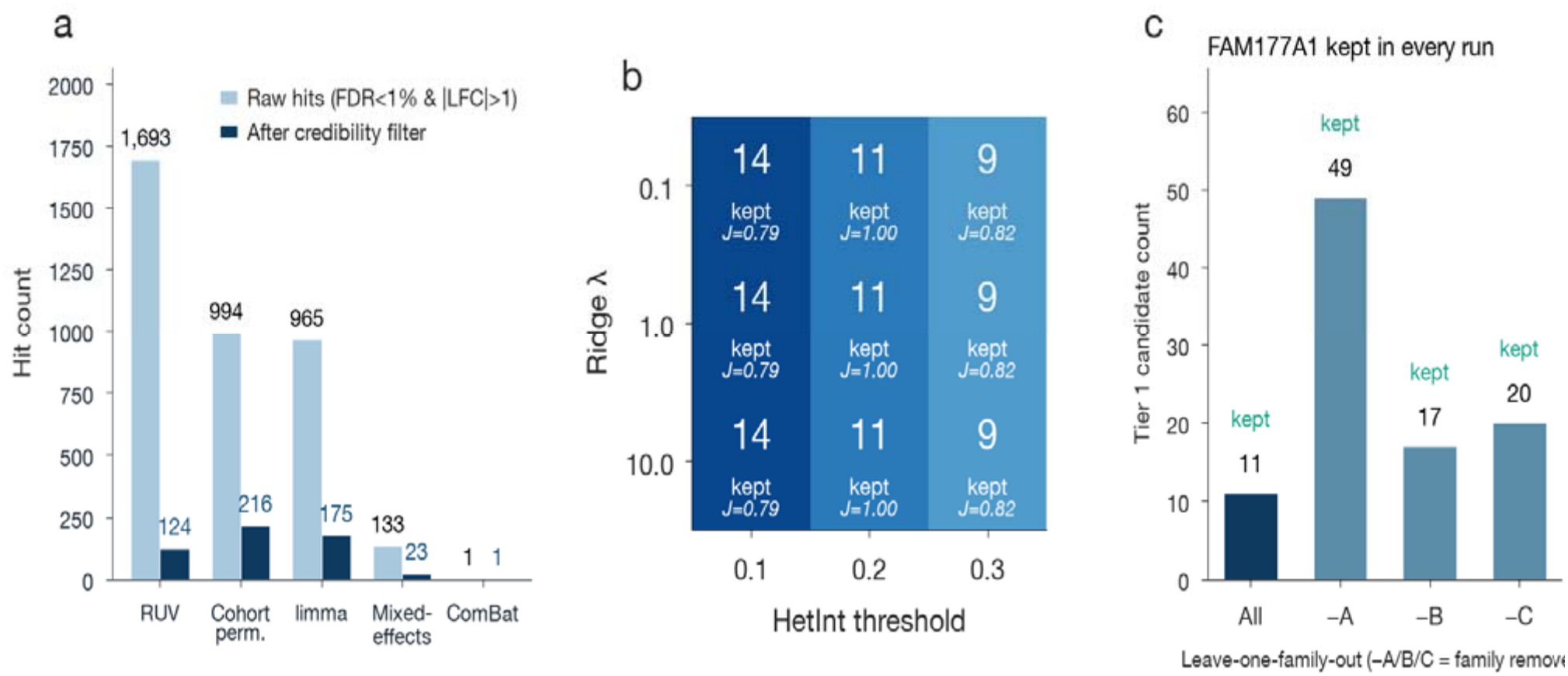
Cross-cohort method comparison, parameter sensitivity, and leave-one-family-out robustness. Two-panel support for the framework’s design. (a) Per-method raw hit count at FDR < 1% and |log2 fold change| > 1 versus survival after the credibility filter, for limma, mixed-effects, ComBat, RUV, and the cohort-balanced permutation (T4). ComBat over-corrects (1 raw hit, 100% survival but trivial); RUV is the most permissive (1,693 raw hits, 7% survival); T4 has the highest survival rate (22%) at a competitive raw hit count. (b) Parameter sensitivity of the Tier 1 list across the ridge penalty λ□{0.1, 1, 10} used in within-cohort age residualization and the HetInt threshold□{0.1, 0.2, 0.3}. Each cell shows Tier 1 size and Jaccard overlap (J) with the reference list at λ = 1, HetInt ≥ 0.2. FAM177A1 retained in every combination; non-FAM177A1 Tier 1 panel ≥ 0.79 overlap throughout. (c) Leave-one-family-out robustness: Tier 1 candidate count with each of the three families removed in turn; FAM177A1 is retained as Tier 1 in every run.

**Supplementary Figure S3.**
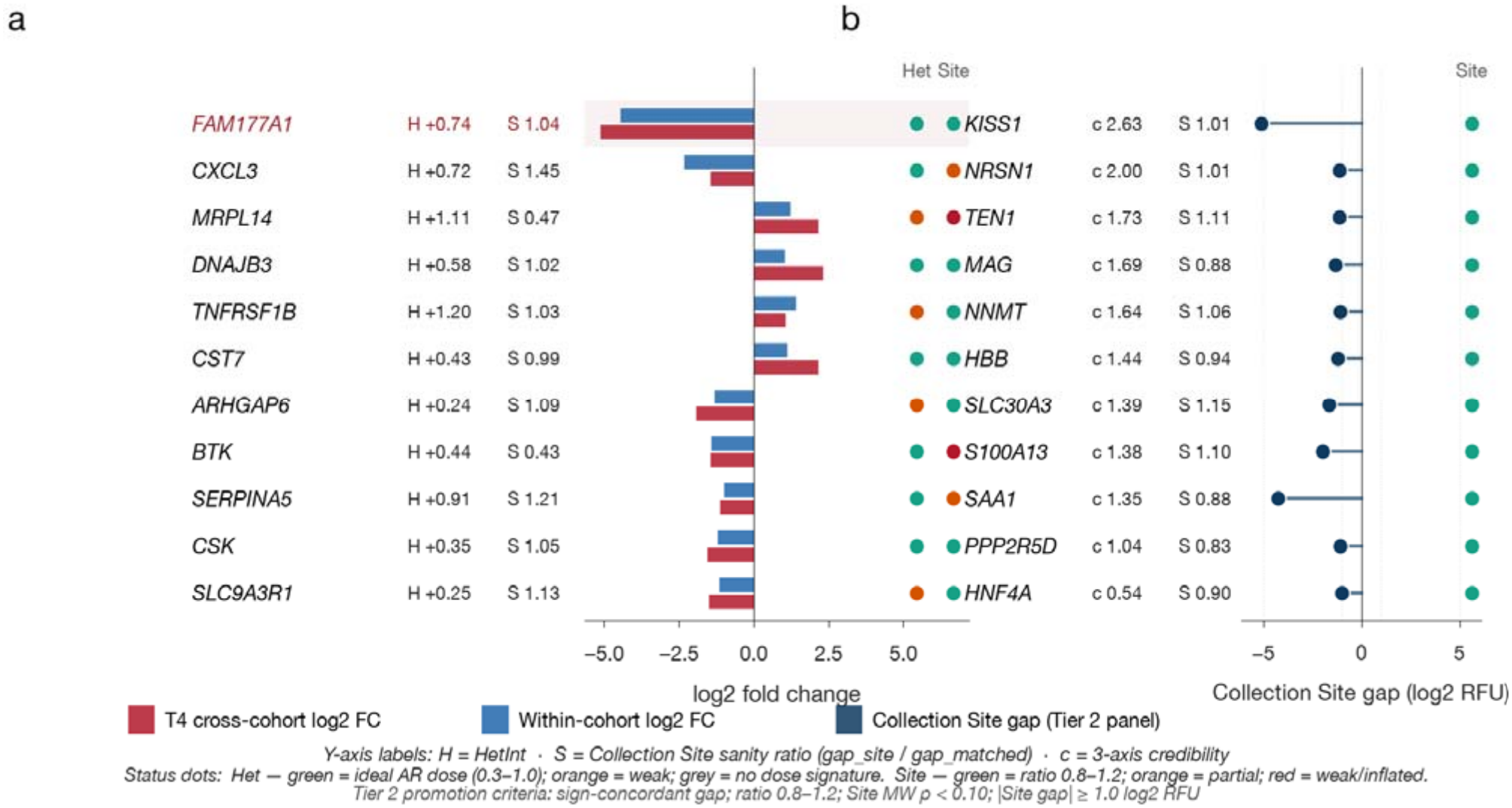
Tier 1 effect-size forest and Tier 2 Site-matched promotion candidates. (a) Tier 1 effect-size forest. Effect sizes for all 11 Tier 1 candidates: T4 cross-cohort log2 fold change (red) and within-cohort age-residualized log2 fold change (blue), with HetInt printed at right. Color of HetInt text: green = ideal autosomal-recessive dose range (0.3 ≤ HetInt ≤ 1.0); orange = weak / out-of-range; grey = no dose signature. The Site badge to the right reports the Collection Site sanity ratio (gap_site / gap_matched) with green = ratio preserved (0.8–1.2), orange = partial, red = weak or inflated. Candidates sorted by combined credibility (highest at top); FAM177A1 dominates on both effect-size axes and falls in the ideal AR dose range. (b) Tier 2 Site-matched promotion candidates. Of the 31 Tier 2 candidates, 11 meet the Site-matched promotion criteria applied to Tier 1 (sign-concordant gap; ratio 0.8–1.2; Site Mann–Whitney p < 0.10; |Site gap| ≥ 1.0 log2 RFU). The horizontal lollipop shows the Collection Site gap for each promotion candidate, ordered by 3-axis credibility (highest at top). 3-axis credibility and Site ratio are annotated to the right of each candidate. These Tier 2 candidates remain Tier 2 in the original framework; the Site-matched evidence is reported as an additional layer for the validation reader.

**Supplementary Figure S4.**
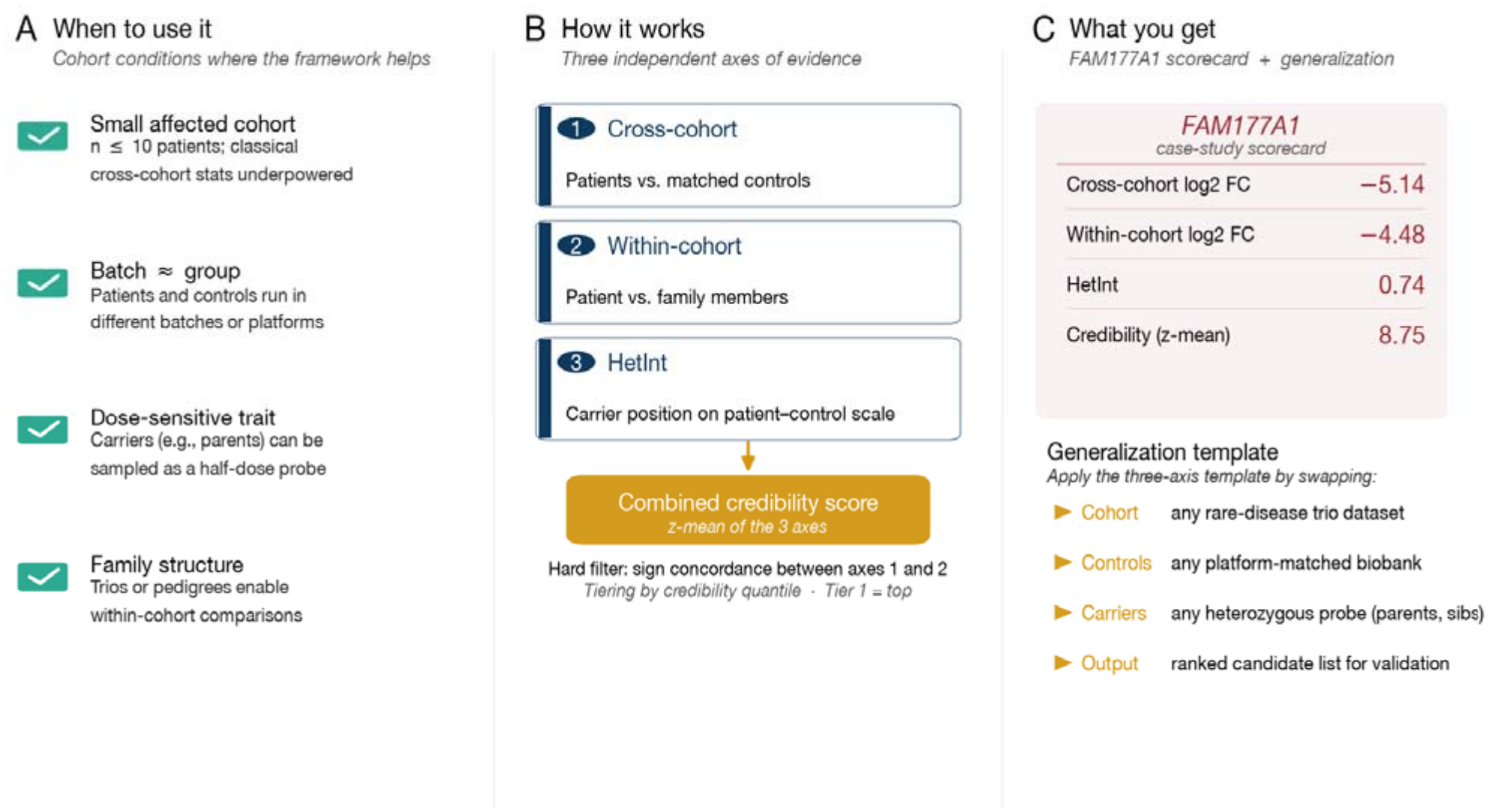
A reusable framework for small-cohort rare-disease plasma proteomics. Methodological supplementary figure positioning the three-axis credibility framework as a domain-general tool for other rare-disease groups facing small, batch-confounded plasma proteomic cohorts. (a) “When to use it”; four cohort conditions for which the framework is appropriate (small n, batch ≈ group, dose-sensitive trait, available family structure). (b) “How it works”; the three independent evidence axes converge on a combined credibility score: Axis 1 = cohort-balanced cross-cohort permutation, Axis 2 = within-cohort age-residualized contrast, Axis 3 = heterozygote-intermediate carrier position. A hard sign-concordance filter between Axes 1 and 2 is enforced; tiering by credibility quantile defines validation priority (Tier 1 = top). (c) “What you get”; FAM177A1 case-study scorecard (cross-cohort log2 FC −5.14; within-cohort log2 FC −4.48; HetInt 0.74; credibility 8.75) above a generalization checklist showing how the same template applies to any trio-style rare-disease cohort with platform-matched controls. ## Notes - All legends ≤300 words per OJRD limit - Multi-panel figures uploaded as single composite file per OJRD - Figure widths designed for OJRD: 85 mm (half-page) or 170 mm (full-page)

**Supplementary Figure S5.**
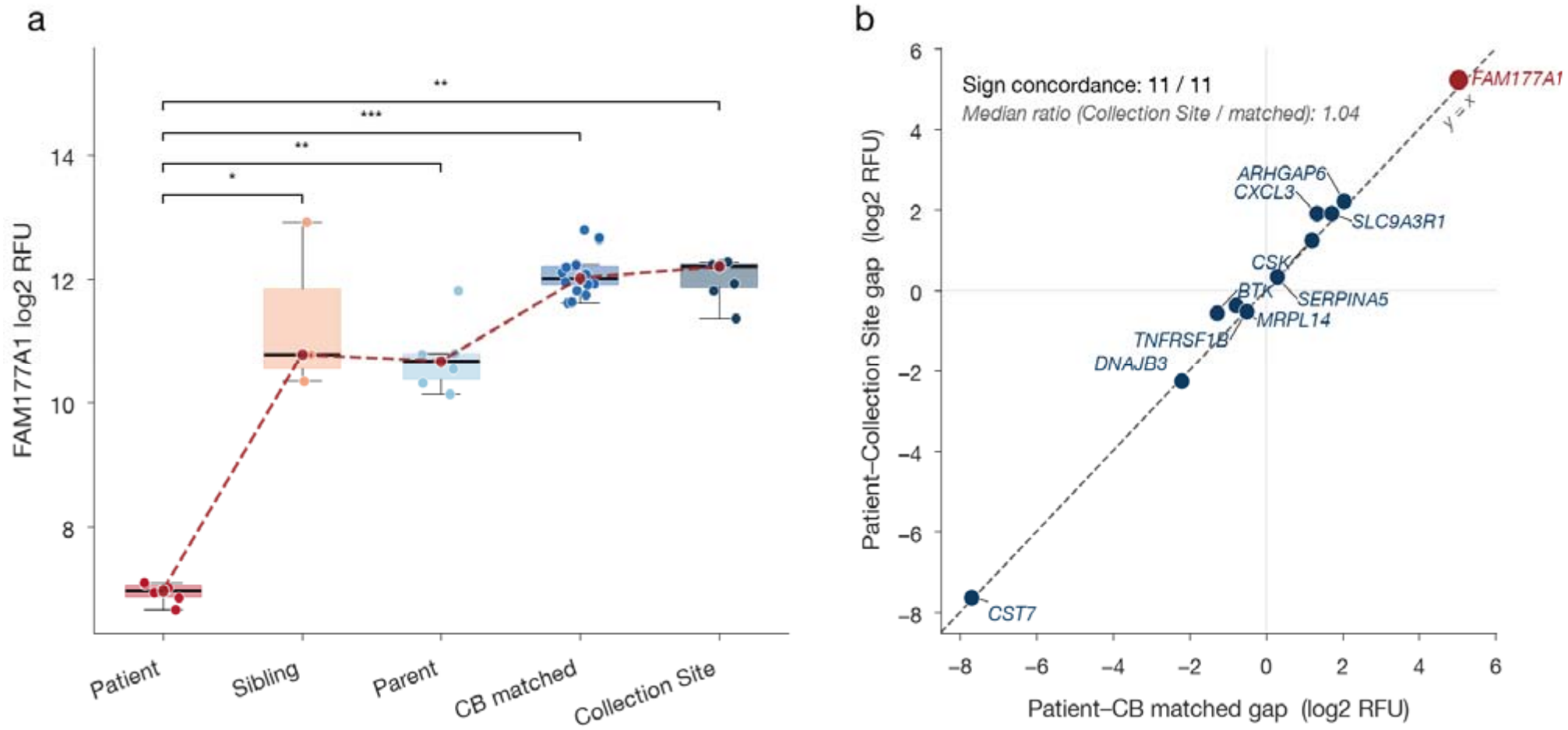
Collection Site batch-matched control comparison.Headline-finding robustness against the batch-equals-group concern at the individual-sample level. All 15 FAM177A1 samples were run on a single SomaScan plate (PLT29727, plate run date 2024-02-16); the 18 age- and sex-matched COMBINEDBrain controls used for the cross-cohort axis were run on separate plates, on SomaScan v5.0. We identified a small set of true CB Controls (AffectedControl = “Control” in the master CB metadata) drawn at the same Collection Site as our Family A (2023-10-29; n = 3) and Family C / ±1 day (2023-10-12, 2023-10-13; n = 4), yielding a 7-donor Collection Site true-Control panel that is non-overlapping with the original 18 matched controls. (a) FAM177A1 plasma log2 RFU across the four FAM177A1 sample groups plus the two CB Control panels. Stat brackets show pairwise Mann–Whitney U comparisons against the FAM177A1 patient group (* p < 0.05, ** p < 0.01, *** p < 0.001). The patient-to-control gap is +5.03 log2 RFU against the original 18 matched CB controls and +5.22 log2 RFU against the 7 Collection Site true Controls (ratio 1.04); both comparisons p < 0.01 by Mann–Whitney U. (b) Patient-to-control gap (median log2 RFU difference) for all 11 Tier 1 candidates, computed against the original 18 matched CB controls (x-axis) versus the 7 Collection Site true Controls (y-axis). All 11 candidates lie close to the y = x diagonal; sign concordance 11 / 11; median ratio 1.04. The Tier 1 set is not driven by the plate-run-date axis.

**Supplementary Figure S6.**
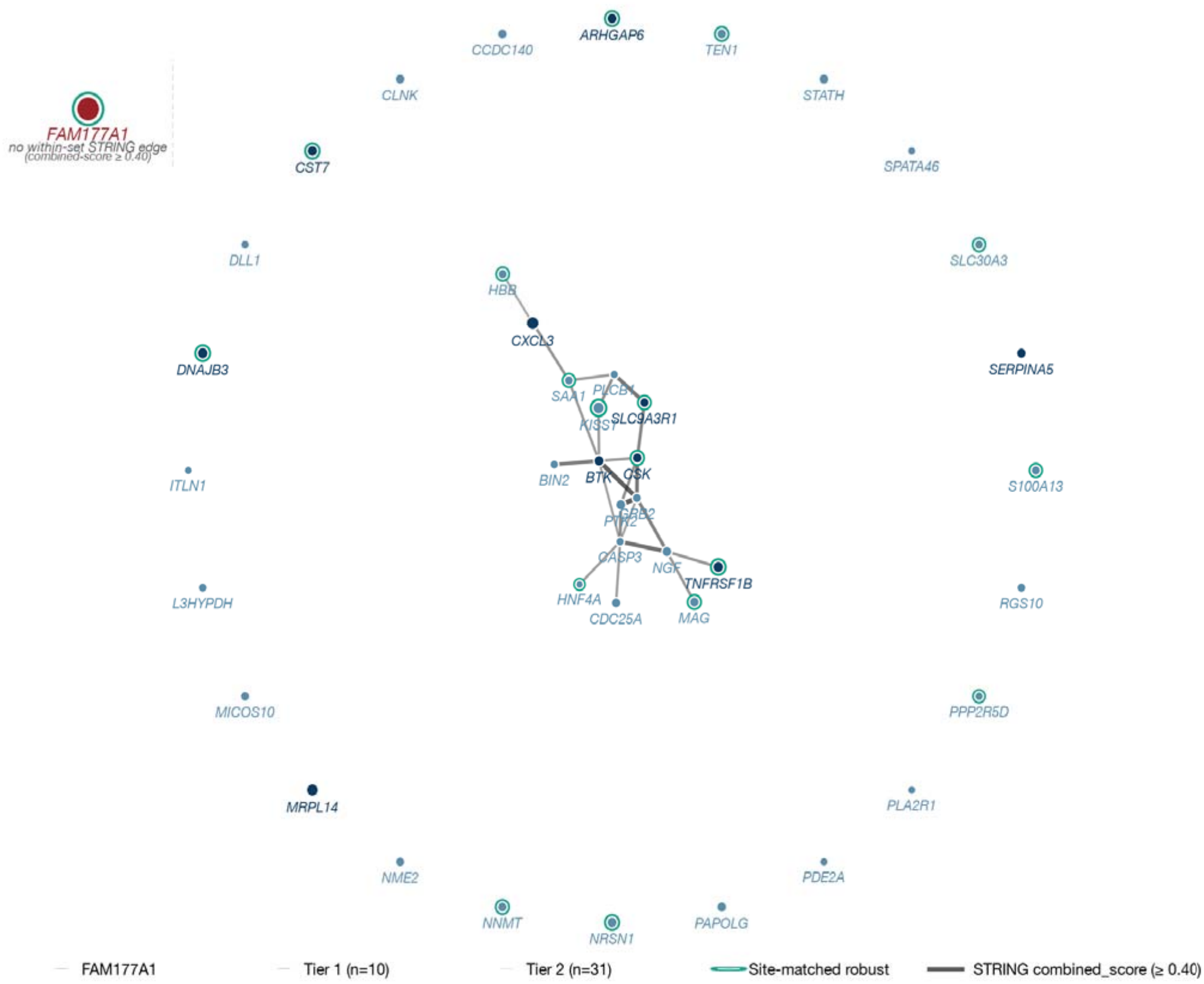
STRING v12 protein interaction network of the 42 credibility-shortlist proteins. Functional protein-protein interaction network of all 42 credibility-framework candidates (11 Tier 1 + 31 Tier 2) fetched from the STRING v12 database (Homo sapiens, combined_score ≥ 0.40). A central connected component of 17 proteins anchors a biology cluster around BTK / GRB2 / CSK with additional Tier 2 members (NGF, CASP3, PTK2, MAG, KISS1, PLCB1, BIN2, CDC25A) and a small CXCL3 / HBB / SAA1 inflammation triad; the remaining 25 proteins, including FAM177A1 itself, have no within-set STRING edges at this confidence threshold and are arranged in a ring around the connected cluster for readability. Node size is proportional to 3-axis credibility; node color encodes Tier 1 (navy), Tier 2 (grey), or FAM177A1 (red); a green ring marks Site-matched robust candidates. Edge width and opacity scale with STRING combined_score. FAM177A1 has no high-confidence within-set interactor; this reflects its current sparse annotation in public PPI databases rather than absence of biological connectivity.

**Supplementary Figure S7.**
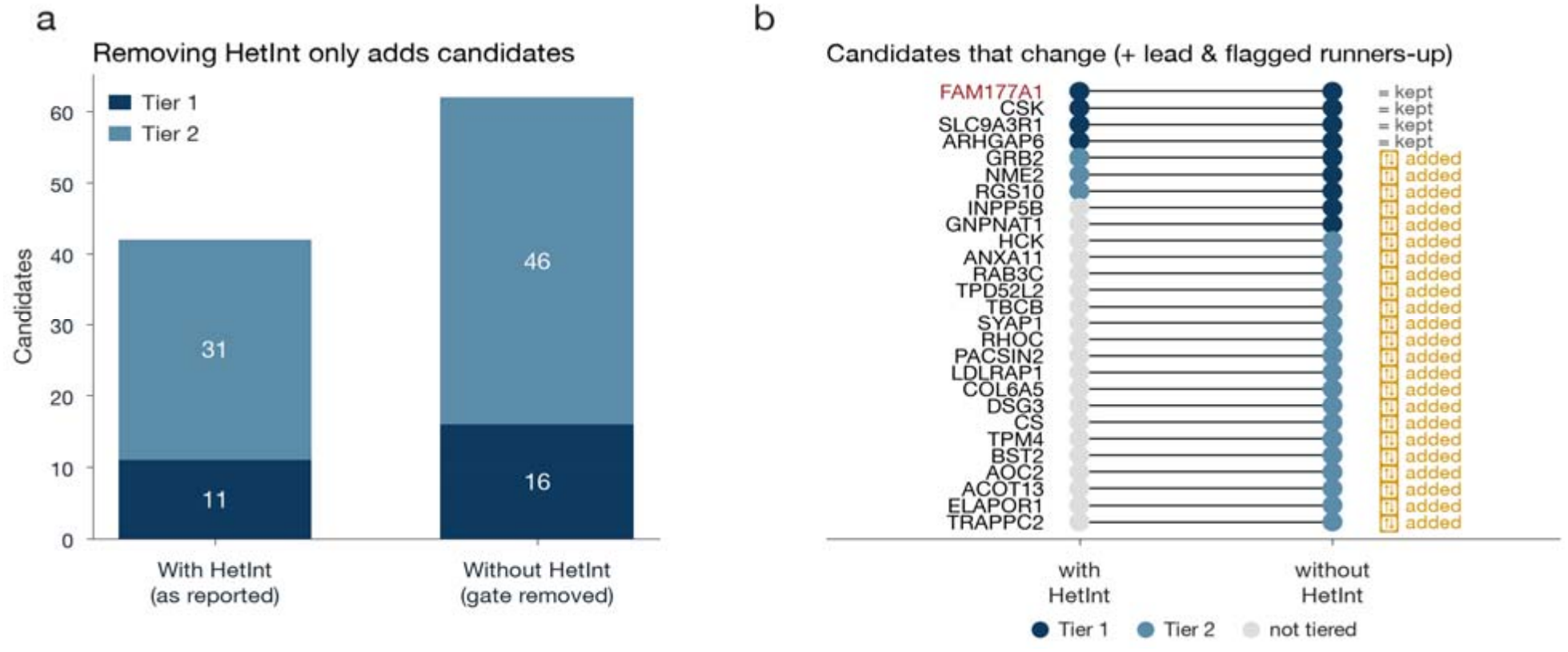
HetInt ablation sensitivity. Test of whether the Axis-3 heterozygote-intermediate (HetInt) gate manufactures the tiered set’s dose-response ordering. (a) Tier 1 and Tier 2 candidate counts with the HetInt gate applied (as reported) versus removed; removing the gate expands both tiers (Tier 1 11 → 16; Tier 2 31 → 46) and removes no candidate. (b) Per-candidate tier assignment under each rule for candidates that change plus the lead and reviewer-flagged runners-up; FAM177A1, ARHGAP6, SLC9A3R1, and CSK remain Tier 1 with and without HetInt. HetInt therefore acts as a conservative filter that prunes candidates lacking a clean carrier dose signature, not as the origin of the tiered signal.

